# Constitutive expression of the *OsNAS2* gene in wheat enhances arbuscular mycorrhizal colonisation, with trade-offs in grain zinc bioaccessibility

**DOI:** 10.64898/2026.12.22.776035

**Authors:** Rucha Patil, Stephanie J. Watts-Williams, Bettina Berger, Chris Brien, Nathaniel Jewell, Jesse T. Beasley, Alexander A. T. Johnson

## Abstract

Biofortification of staple food crops such as wheat (*Triticum aestivum* L.) with essential micronutrients including zinc (Zn) and iron (Fe) will contribute to future food and nutrition security for the human population. Agronomic biofortification strategies including fertiliser application, and plant associations with arbuscular mycorrhizal (AM) fungi, which can both increase Zn and Fe in staple crops. Nicotianamine synthase (NAS) enzymes play important roles in Zn and Fe chelation, uptake and transport in plants and their overexpression in cereals has been associated with enhanced grain micronutrient loading and, thus, genetic biofortification. Here, we investigated the interaction between the of constitutive expression of the rice *OsNAS2* gene and AM fungal inoculation in wheat. Plants of two independent *OsNAS2* constitutive expression (CE-OsNAS2) lines and two control genotypes – a wild type (WT) and null line – were inoculated with the AM fungus *Rhizophagus irregularis* and grown under low (5.5 mg kg ¹) or high (35 mg kg ¹) plant-available P concentrations. Root AM colonisation, plant growth, shoot P accumulation, grain mineral concentration, and grain *in vitro* Zn bioaccessibility were measured. The CE-OsNAS2 lines exhibited greater root AM colonisation in both P treatments, compared to WT and null controls. Grain Zn and P concentrations increased with AM colonisation in CE-OsNAS2 plants, yet grain Zn bioaccessibility decreased, likely due to elevated phytate accumulation. Grain Fe concentrations and bioaccessibility were unaffected by AM colonisation. Collectively these results show that *OsNAS2* overexpression strengthens AM symbiosis and enhances grain Zn loading in wheat, but with trade-offs for grain nutritional quality.

## Introduction

The challenge of providing adequate, nutritious food for a growing human population is one of the most pressing issues of the 21st century. Despite major advancements in our ability to produce food, a lack of essential vitamins and minerals (i.e. hidden hunger) continues to affect over two billion people worldwide (WHO, 2021). Among these deficiencies, Zn and Fe deficiencies are especially prevalent and lead to impaired cognitive development, weakened immune systems and higher morbidity (Cakmak & Kutman, 2018). Wheat (*Triticum aestivum L.*) is one of the world’s most important staple crops, however, its contribution to food security is limited by bioaccessibility (release from the food matrix during digestion) and bioavailability (absorption and utilisation by the body) of essential minerals in the grain. It is estimated that only 25% of Zn and as little as 10% of Fe in wholegrain wheat are bioavailable for human absorption (Gupta et al., 2023). This constraint arises largely from phytic acid, which complexes with divalent cations such as Zn and Fe in the aleurone layer and embryo of the grain and forms insoluble compounds that have reduced uptake in the human gastrointestinal tract (Egli et al., 2004; Hotz & Gibson, 2007). Genetic biofortification strategies targeting micronutrient transport and storage pathways in cereals represent an effective method to improve nutrient bioavailability in wheat grain. Constitutive overexpression of nicotianamine synthase (NAS) genes in wheat enhances the conversion of S-adenosylmethionine (SAM) into nicotianamine (NA) and 2′-deoxymugineic acid (DMA) (Beasley, Hart, et al., 2019; Lee et al., 2012; Singh et al., 2017). Both NA and DMA are low molecular weight chelators that work together to solubilize, mobilize, and transport Fe and Zn to developing plant tissues, including the grain (Curie et al., 2009; Inoue et al., 2009). Wheat lines constitutively expressing *OsNAS2*, a rice (*Oryza sativa L.*) NAS gene, exhibit 2-fold increases of grain Fe concentration and 3-fold increases of grain Zn concentration, compared with non-transgenic controls (Beasley, Bonneau, et al., 2019; Singh et al., 2017). Importantly, elevated NA also improves grain micronutrient bioaccessibility, particularly for Fe and Zn, as demonstrated through *in vitro* digestion assays (Beasley et al., 2020; Beasley, Hart, et al., 2019; Eagling et al., 2014; Zheng et al., 2010).

Soil biology and the activity of arbuscular mycorrhizal (AM) fungi are important factors that influence plant nutrient acquisition. AM fungi colonize the roots of approximately 80% of terrestrial plant species, including wheat (Smith & Read, 2008). Through extensive hyphal networks they extend the functional root system and enhance the uptake of poorly mobile nutrients such as phosphorus (P) as well as micronutrients like Zn and Fe (Ivanov et al., 2019; Luginbuehl & Oldroyd, 2017; Pellegrino et al., 2015; Wipf et al., 2019). In cereals, the primary nutritional benefit of AM symbiosis is improved P uptake, however, improvements to Zn and Fe uptake have also been reported (Bonfante & Genre, 2010; Ivanov et al., 2019; Luginbuehl & Oldroyd, 2017; Wipf et al., 2019). In wheat, AM colonisation can increase P uptake by up to ∼90% and Zn uptake by ∼25% (Lehmann & Rillig, 2015), and Zn isotope tracing has shown that the mycorrhizal pathway can contribute as much as 24.3% of aboveground Zn in cereals (Coccina et al., 2019). These mycorrhizal benefits are most evident under soil P limitation, where fungal hyphae access and mobilize sparingly available pools of nutrients (including Zn associated with soil particles) that are otherwise inaccessible to plant roots (Abu-Elsaoud et al., 2017; Tran et al., 2021). The magnitude and direction of wheat responses to AM fungi are tightly governed by soil P status. Under low P, plants typically upregulate signals and transport systems conducive to symbiosis, and mycorrhizal foraging substantially augments P uptake. In eight Australian wheat varieties, AM fungi-colonized plants accumulated more grain P and Zn without an increase in grain phytate, resulting in greater estimated Zn and Fe bioavailability (Nguyen et al., 2026). Under high P, plants often downregulate the mycorrhizal association because nutrient benefit declines (Smith & Read, 2008; Smith et al., 2011). The nutrient dependence between plants and AM fungi represents an important trade-off: colonized plants divert a significant fraction of recently fixed carbon to AM fungi, commonly estimated to be 10% - 20% of total photosynthate, to support fungal growth and metabolite exchange (Smith & Read, 2008; Smith et al., 2011). When P is scarce, nutritional returns on this carbon investment are favorable. When P is abundant, the carbon cost can outweigh gains with consequences for vegetative growth, yield and grain composition. AM fungi also remodel root–rhizosphere function in ways that intersect with micronutrient nutrition. They can alter root exudation profiles, modify transporter expression, and shift within-plant nutrient partitioning (Chu et al., 2020; El Mazlouzi et al., 2020, 2022). Such changes help explain why mycorrhizal wheat often shows higher Zn accumulation, particularly in P-poor soils, yet the final nutritional value depends on grain chemistry (e.g., phytate) as much as the total Zn delivered. Previous studies have suggested that AM fungi can also indirectly facilitate Fe uptake by altering the soil microbiome. The presence of AM fungi in soil has been shown to increase the abundance and diversity of other microorganisms, including bacteria and fungi, which may enhance Fe solubilization and uptake by plants (Agnolucci et al., 2019; Rashid et al., 2016). For example, AM fungi inoculation increased the abundance of Fe-solubilizing bacteria such as Bacillus, Pseudomonas, and Rhizobium, which were found to be positively correlated with Fe uptake by plants (Mishra et al., 2016; Rashid et al., 2016). It is suggested that the improved Fe availability and uptake by plants is likely due to the increased activity of these bacteria, which secrete organic acids and other Fe-chelating compounds that make Fe more available for plant uptake (Liu et al., 2023; Tamayo et al., 2018). The indirect effects of AM fungi on plant Fe uptake may be particularly important in soils with low Fe availability, where competition for Fe among microorganisms is high and Fe uptake by plants is limited.

Genetically modified crops optimized for both enhanced nutrient acquisition and symbiotic efficiency have the potential to deliver major benefits in terms of yield, stress resilience, and grain nutrition (Borrill et al., 2014). However, the extent to which NAS gene overexpression in wheat interacts with AM symbiosis under contrasting P supply remains unexplored. This study aimed to fill this critical knowledge gap by examining how AM fungal colonisation affects the yield and nutritional composition of wheat lines constitutively expressing the rice *OsNAS2* gene. Specifically, we compared two wheat *OsNAS2* overexpression lines and three control genotypes to determine the impact of AM fungal colonisation on:

1. Plant biomass and grain yield under low and high soil P conditions.
2. Grain nutritional quality with a focus on grain P, Fe, and Zn concentration.
3. Grain micronutrient bioaccessibility.

## Materials and methods

### Plant material and treatments

The plant growth experiment was conducted from June to October 2023 in the Smarthouse facility at the Australian Plant Phenomics Network (APPN) Plant Accelerator, Adelaide University, Australia. Four wheat (*Triticum aestivum* cv. Gladius) genotypes were used in this study: two genotypes constitutively expressing the rice nicotianamine synthase 2 (*OsNAS2*) gene (CE-OsNAS2-15 and *CE-OsNAS2-2* throughout) alongside the wild type (WT throughout) and *CE-OsNAS2-Null* (*CE-OsNAS2-Null* throughout). These genotypes were grown in two arbuscular mycorrhizal (AM) fungal inoculation conditions (inoculated, hereafter AM; and non-inoculated, hereafter non-AM) and two soil phosphorus (P) conditions (low P and high P). The AM treatment was provided to half of the pots by thoroughly mixing inoculum (comprising four isolates of *Rhizophagus irregularis*, Start Up Ultra, Microbe Smart Pty Ltd, Australia) at a rate of 1.5 g per pot. The high soil P treatment was delivered to half of the pots via potassium phosphate (KH_2_PO_4_) solution mixed thoroughly, which received 25 mg P kg^-1^ and no additional P was delivered to the other half pots as the low soil P treatment. The plant-available (Colwell-extractable) P concentration in the soil that received high P treatment was 35 mg P kg^-1^ and in the soil that received low P treatment was 5.5 mg P kg^-1^ (**ST2**).

### Plant growth and development

Prior to sowing, wheat seeds were surface sterilized by shaking in a 10% (v/v) sodium hypochlorite solution for 15 min before being rinsed well in reverse osmosis (RO) water. The seeds were sown in 0.8L pots holding 1.1 kg of 1:1 sand/soil mix that was sterilized by autoclaving twice, dried and homogenized prior to use (0 DAP). Plants were grown on a bench in a glasshouse without supplemental lighting for 14 days at room temperature (mean room temperature during the day/night was 19°C/17°C). At 14 DAP, the plants were moved into the Smarthouse at the APPN facility where a split-unit experimental design was employed with five blocks each occupying four lanes × four positions. Each block was divided into four main units of four carts in two lanes × two positions. Four genotypes were randomized to the four main units within each block while four combinations of the soil P and AM fungi treatments are randomized to the four carts within main unit. The design was constructed and randomized as previously described in (Brien, 2023), a package for the R statistical computing environment (R Core Team, 2023). The mean temperature in the Smarthouse during the day/night was 22 °C/15 °C and mean light intensity at midday during the growing period was 806 μmol m^2^ s^-1^. The average temperature and humidity during the growing period was 17.3°C and 53.3%, respectively. The capture of high-throughput phenotyping data commenced from 14 DAP, and from then plants were also watered automatically to 10% (w/w) gravimetric soil water content daily. During their growth period, plants were fertilized using 10mL of modified Long-Ashton solution (P omitted, **ST3**). Plants received fertilizer treatment once every two weeks from 15 DAP until 48 DAP and weekly from 49 DAP until maturity. Plants also received an additional 50 mg nitrogen (N) each as NH_4_NO_3_ solution, as 25 mg first on 42 DAP and second on 52 DAP.

### Root sampling and AM fungi quantification

At 112 DAP, sub-samples of fresh roots were taken from each pot using a steel soil corer (15-mm diameter). The subsamples of fresh roots (∼100 mg) were washed gently free of soil over a 1mm sieve. Clean root sub-samples were submerged in 50% ethanol for at least 24 hr. Then, roots were rinsed with DI water and moved into a 10% potassium hydroxide (KOH) solution for seven days, before being thoroughly rinsed and stained in a 5% ink in vinegar solution following Vierheilig, Coughlan, Wyss, and Piche (1998). Stained roots of AM and non-AM plants were then viewed under a microscope and per cent root length colonisation determined by the gridline intersect method (Giovannetti & Mosse, 1980) on at least 100 intersects per sample.

### Plant harvest and wholegrain sample preparation

Destructive harvest of plants took place upon maturity and dried up shoots at 137 DAP. The entire above-ground shoot biomass was collected and weighed fresh. Subsequently, the biomass was oven-dried at 40°C for 48 hours. After drying, the total dry shoot biomass weight was recorded. The plants were then threshed to separate grain from spikes. Total grain weight per plant was measured and is reported in this study. The dried grain were subsequently ground (60 seconds, 25000 rpm) into a fine powder using a tube-mill (<u>Tube Mill</u> <u>Control</u>, IKA, Staufen, Germany). This wholegrain powder sample was used for analysis of total elemental concentration and bioaccessibility.

### Projected shoot area (PSA)

Imaging the plants in the Smarthouse was carried out daily from DAP 14 to DAP 69 inclusive using RGB cameras. Based on the retained images, the Projected Shoot Area (PSA kpixels) of each plant was calculated as the sum of the number of plant pixels from three camera views, comprising two side views and a view from above. The imaging data was prepared using the SET method described by Brien et al. (2020). Computations were carried out using the growthPheno (Brien, 2023c), a package for the R statistical computing environment (R Core Team, 2023). The absolute PSA growth rates (PSA AGR kpixels day^-1^) and the relative PSA growth rates (PSA RGR day^-1^) were calculated by differencing consecutive PSA and ln(PSA) values, respectively, and dividing by the time differences. Following exploratory smoothing of the PSA using the traitSmooth function from growthPheno, smoothed PSA (sPSA) was produced by logarithmic smoothing of the PSA that employed P-splines with the smoothing penalty set to three. The smoothed growth rates sPSA AGR and sPSA RGR were computed from the sPSA, analogously to the PSA AGR and PSA RGR.

### Total elemental quantification

A sub-sample of the ground wholegrain samples were analyzed for total elemental concentrations using inductively coupled plasma - optical emission spectroscopy (ICP-OES) by <u>Nutrient Advantage®</u> ( Nutrient Advantage Laboratory, Werribee VIC 3030) on a Perkin Elmer 8300 DV ICP-OES (Syngystix v3.0). Elemental concentrations were determined by nitric acid/hydrogen peroxide digestion. Samples were added with 2 mL 69% HNO3 and 0.5 mL 30% H2O2, mixed and heated to 120C for 2 hours, then diluted with 4.5 mL H2O (1:2.75 sample:matrix ratio). Random and targeted repeat digestion and analysis was performed to provide confidence. Multiple emission lines were viewed to check for spectral interference. All elemental wavelengths reported were viewed in radial configuration.

### Bioaccessibility analysis

#### *In-vitro* digestion of bread samples

A sub-sample of the ground wholegrain samples were analyzed for bioaccessibility analysis using the static INFOGEST *in vitro* digestion model which is digested to simulate the human digestive conditions. Simulated salivary fluid (SSF), simulated gastric fluid (SGF), and simulated intestinal fluid (SIF) were prepared using electrolyte stock solutions of KCl, KH_2_PO_4_, NaCl, MgCl_2_(H_2_O)_6_, (NH_4_)_2_CO_3_ and CaCl_2_(H_2_O)_2._ Grain sample (0.45 g) was mixed with dH_2_O (0.5 mL) to prepare 1.5 g swallowable boluses, and all phases of digestion. For the oral phase, SSF (1.5 mL, pH 7.0) was added to a bolus and pH adjusted to 7.0, prior to the addition of human salivary α-amylase (Sigma Aldrich A655; for a final concentration of 75 U/mL) and incubation (2 minutes, 200 r.p.m., 37 ◦C). Following completion of the oral phase, samples were combined with SGF (3.2 mL, pH 3.0) and pH of the mixture was adjusted to 3.0 using HCl (4M), prior to the addition of pepsin (Sigma Aldrich P6887; for a final concentration of 2000 U/mL) and incubation (2 hours, 200 r.p.m., 37 ◦C). Post-incubation, the pH was raised to 7.0 using NaOH (8M). For the intestinal phase, samples were combined with SIF (4.4 mL, pH 7.0) and pH of the mixture was adjusted to 7.0 using NaOH (8M), prior to addition of pancreatin (Thermo Fisher J62162; for a final concentration of 100 U/mg) and bovine bile solution (Sigma Aldrich B3883; for a final concentration of 10 mM). Extra 0.2mL human salivary α-amylase (Sigma Aldrich A655; for a final concentration of 75 U/mL) was added during the intestinal phase digestion to account for bread samples’ high starch content, prior to incubation (2 hours, 200 r.p.m., 37 ◦C) as recommended in the original protocol.

#### ICP-OES analysis

After complete INFOGEST digestion, the bread samples were centrifuged (15 minutes; 4000 r.p.m.) and the resulting supernatant was centrifuged (15 minutes; 4000 r.p.m.) again to obtain a clear supernatant suitable for ICP-OES analysis. The final supernatant was snap frozen in liquid nitrogen and stored at -80◦C prior to analysis. Elemental concentrations in digested supernatants (mg/L) were determined using inductively coupled plasma - optical emission spectroscopy (ICP-OES) at the <u>TrACEES Platform</u> (University of Melbourne) on a Perkin Elmer 8300 DV ICP-OES (Syngystix v3.0). Supernatants were defrosted, homogenized and analyzed relative to a 2% nitric acid and hydrogen peroxide sample matrix. Random and targeted repeat digestion and analysis was performed to provide confidence. Multiple emission lines were viewed to check for spectral interference. All elemental wavelengths reported were viewed in radial configuration. Concentrations were expressed in mg/L for the provided solution. Bioaccessibility was calculated at as a percentage of concentration present in the supernatants relative to total concentration of undigested bread, to represent the proportion of that can be absorbed during each phase of digestion using the following formula:

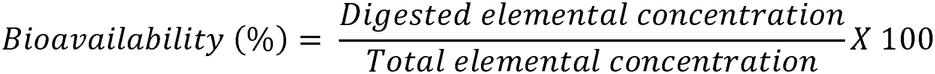

### Statistical analysis

To produce phenotypic estimated marginal means (EMMs) (Searle, Speed & Milliken, 1980), each trait was analyzed using the R packages ASReml-R (Butler et al, 2020) and asremlPlus (Brien, 2023a). The following maximal linear model was fitted to each plant trait:

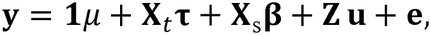

where **y** is the response vector of values for the trait being analyzed; μ is the overall mean in this experiment for the response; **τ** is the vector of fixed effects of interest; **β** is the vector for fixed large-scale spatial effects; **u** is the vector for random large-scale spatial effects;**1** is the vector of ones; **X**_t_,**X**_s_ and **Z** are the design matrices for the corresponding effects; and **e** is the vector of residual effects. The vector **τ**^⊤^ of fixed effects of interest is partitioned as 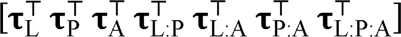, where the main-effect terms **τ**_L_ ,**τ**_P_ and **τ**_A_ allow for consistent differences between Lines, P treatments and Fungi treatments respectively; **τ**_L:P_, **τ**_L:A_ and **τ**_P:A_ allow for two-way interactions between the experimental factors; and **τ**_L:P:A_ allows for three-way interaction. The vector **β** consists of the single vector **β**_B_ for overall differences between Blocks. The random vector **u** comprises the single term **u**_B:M_ for random variation between Mainunits within Blocks. The residual effects, **e**, reflect the random variation between carts containing individual plants. For each trait, the residuals are assumed to be normally distributed with population equal to zero and variance σ^2^.

Wald F-statistics were used to test the significance (α=0.05) of the Line, P and Fungi effects. Testing began with the interaction term. Testing began with the three-way interaction. If this interaction was not significant, tests of the two-way interactions were conducted. Finally, tests were conducted for the main effects of any factors which did not occur in a significant two-factor interaction. Based on these tests, a chosen model that includes only the significant terms of interest was identified for the given trait. For each trait, EMMs that conform to the chosen model were obtained for each combination of Line, P and Fungi. Thus, where factors such as Line were determined to have no significant effect, results were pooled and presented as simplified bar graphs (**Figures 2, 4 and 5**).Least significant differences for α=0.05 [LSD(5%)] were calculated for determining the significance of pairwise differences between the EMMs. To provide error bars that display the significance of the differences between EMMs, Least Significant Intervals (LSIs) were obtained as an EMM ± half-LSD (5%). For each trait, EMMs were extracted according to the selected model. Least significant differences (LSD, 5%) were used for pairwise comparisons among EMMs.

**Figure 1:**
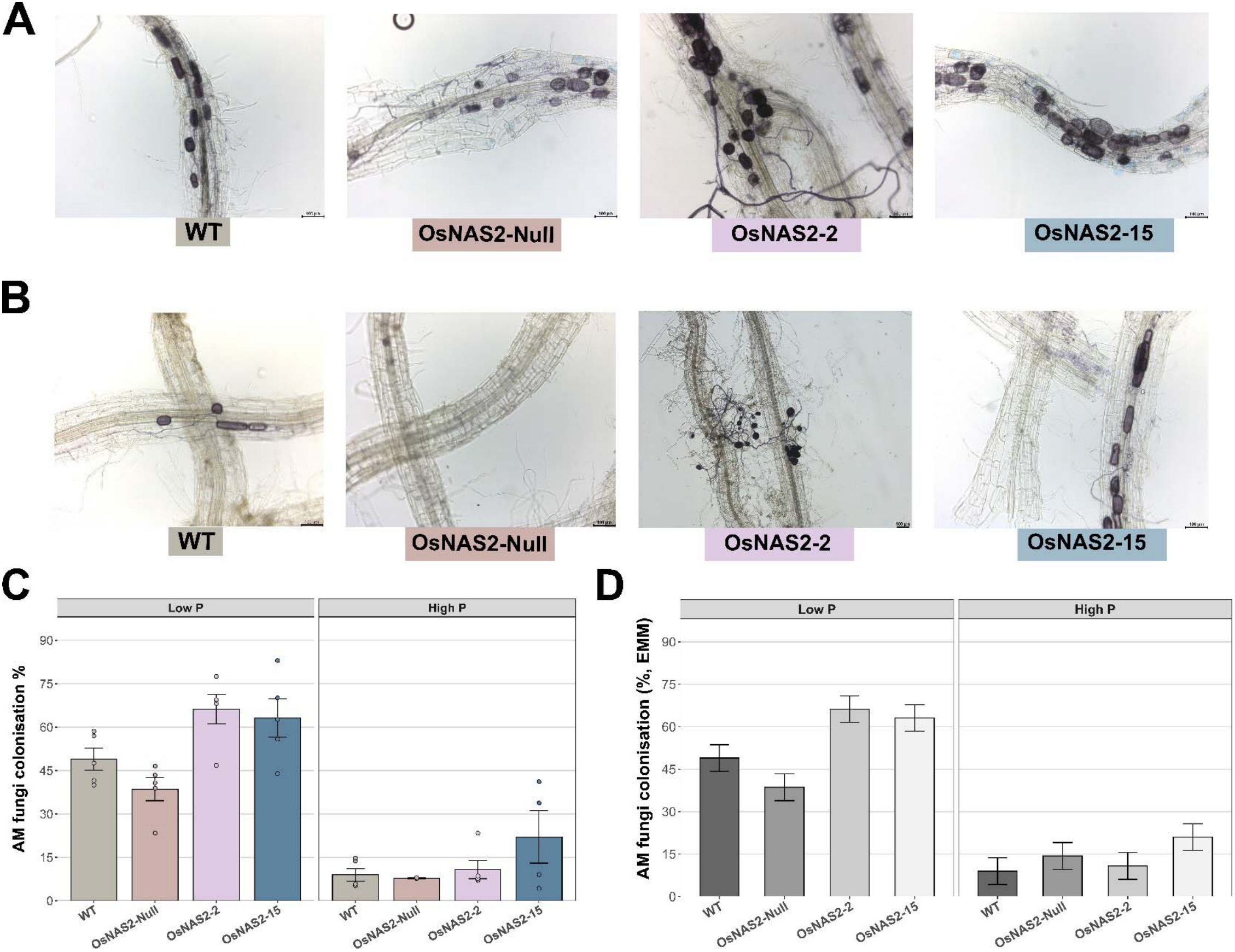
Arbuscular mycorrhizal (AM) fungal colonisation of wheat lines constitutively expressing the rice nicotianamine synthase 2 (*OsNAS2*) gene (*CE-OsNAS2-2* and *CE-OsNAS2-15)*, alongside the wild type (WT) and *CE-OsNAS2-Null* (OsNAS2-Null) controls, inoculated with the AM fungus *Rhizophagus irregularis* (AM, represented by solid line) or uninoculated (non-AM, represented by dotted lines), and grown under low or high soil P availability (5.5 or 35 mg kg ¹ Colwell-extractable P). (**A**) Root colonisation in plants grown under low P. (**B**) Root colonisation in plants grown under high P. (**C**) Mean percentage AM fungal colonisation and the raw data from which they are calculated; error bars are mean ± standard error. (**D**) Estimated marginal means (EMMs) of AM fungal colonisation for genotypes and P treatments. Error bars represent EMM ± half least significant difference (LSD) at 5%; non-overlapping error bars indicate significant differences.

**Figure 2:**
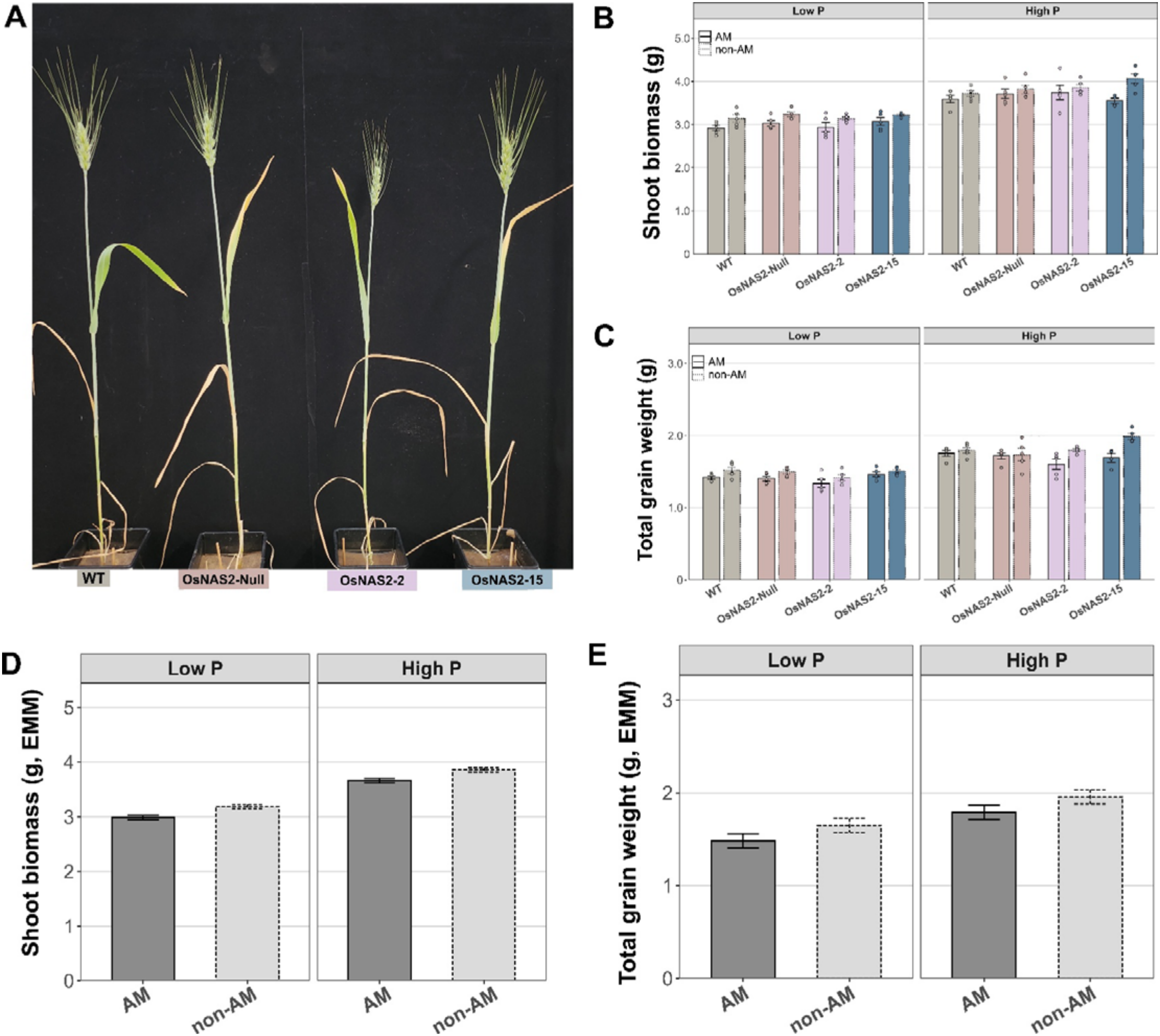
Growth and yield responses of wheat lines constitutively expressing the rice nicotianamine synthase 2 (*OsNAS2*) gene (*CE-OsNAS2-2* and *CE-OsNAS2-15)*, alongside the wild type (WT) and *CE-OsNAS2-Null* (*OsNAS2-Null*) controls, inoculated with the AM fungus *Rhizophagus irregularis* (AM, represented by solid line) or uninoculated (non-AM, represented by dotted lines), and grown under low or high soil P availability (5.5 or 35 mg kg ¹ Colwell-extractable P). (**A**) Representative plants from each genotype grown under low P. (**B**) Means of shoot biomass (g) and the raw data from which they are calculated; error bars are mean ± standard error. (**C**) Total grain weight (g) of AM and non-AM plants. (**D**) Estimated marginal means (EMMs) of shoot biomass across AM and non-AM treatments at both P levels. (**E**) EMMs of total grain weight across AM and non-AM treatments at both P levels. In (**D-E**), error bars represent EMM ± half least significant difference (LSD) at 5%; non-overlapping error bars indicate significant differences. Insignificant effects such as genotype, as determined by the linear model, are pooled and presented as a single bar graph in (**D**) and (**E**).

**Figure 3:**
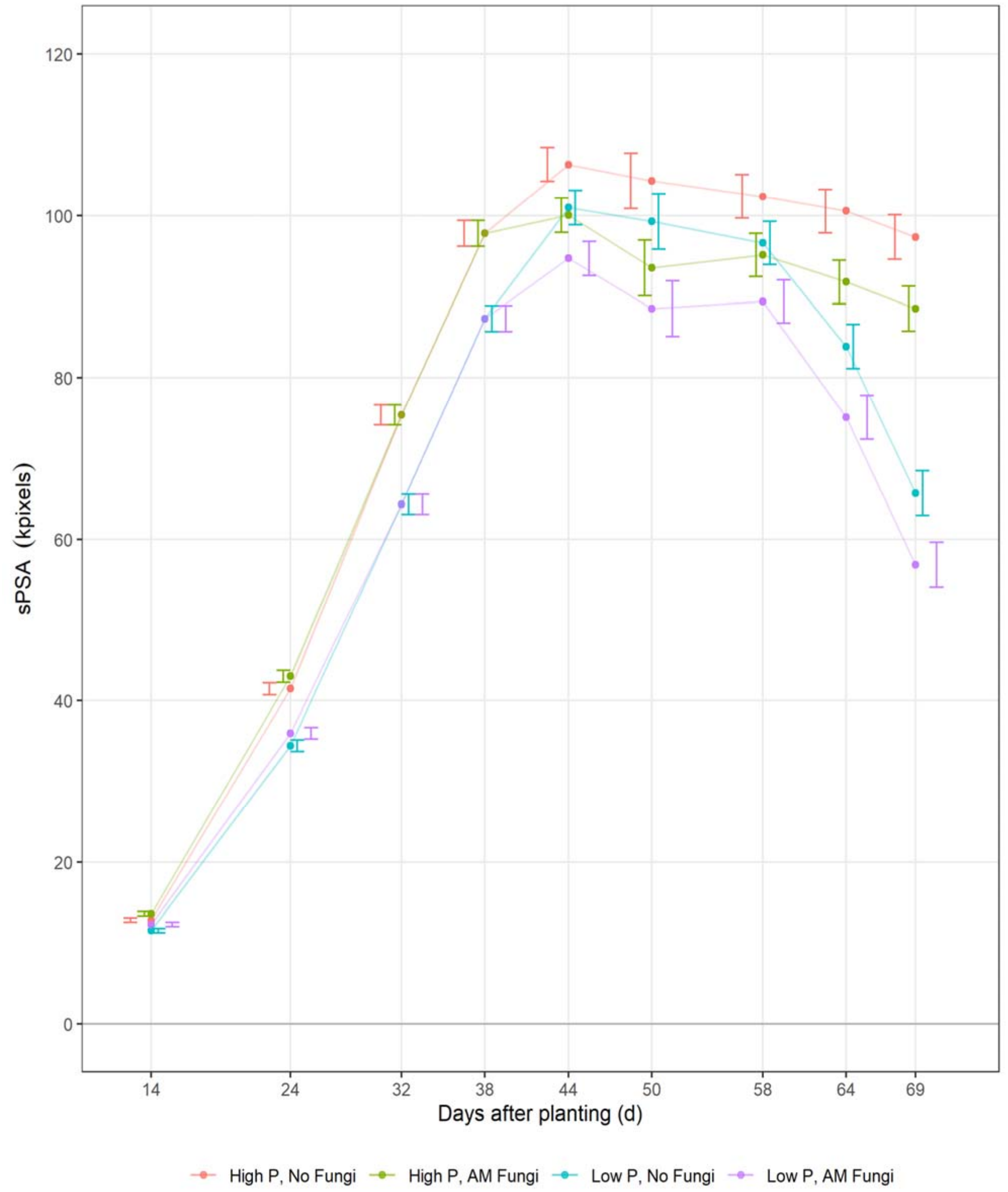
Estimated marginal means (EMMs) for the smoothed Projected Shoot Area (sPSA) of wheat lines constitutively expressing the rice nicotianamine synthase 2 (*OsNAS2*) gene (*CE-OsNAS2-2* and *CE-OsNAS2-15* ), alongside the wild type (WT) and *CE-OsNAS2-Null* (*OsNAS2-Null*) controls, inoculated with the AM fungus *Rhizophagus irregularis* (AM, represented by solid line) or uninoculated (non-AM, represented by dotted lines), and grown under low or high soil P availability (5.5 or 35 mg kg⁻¹ Colwell-extractable P). Error bars are an EMM ± half-LSD (5%). The two EMMs from the same DAP are significantly different if their error bars do not overlap.

**Figure 4:**
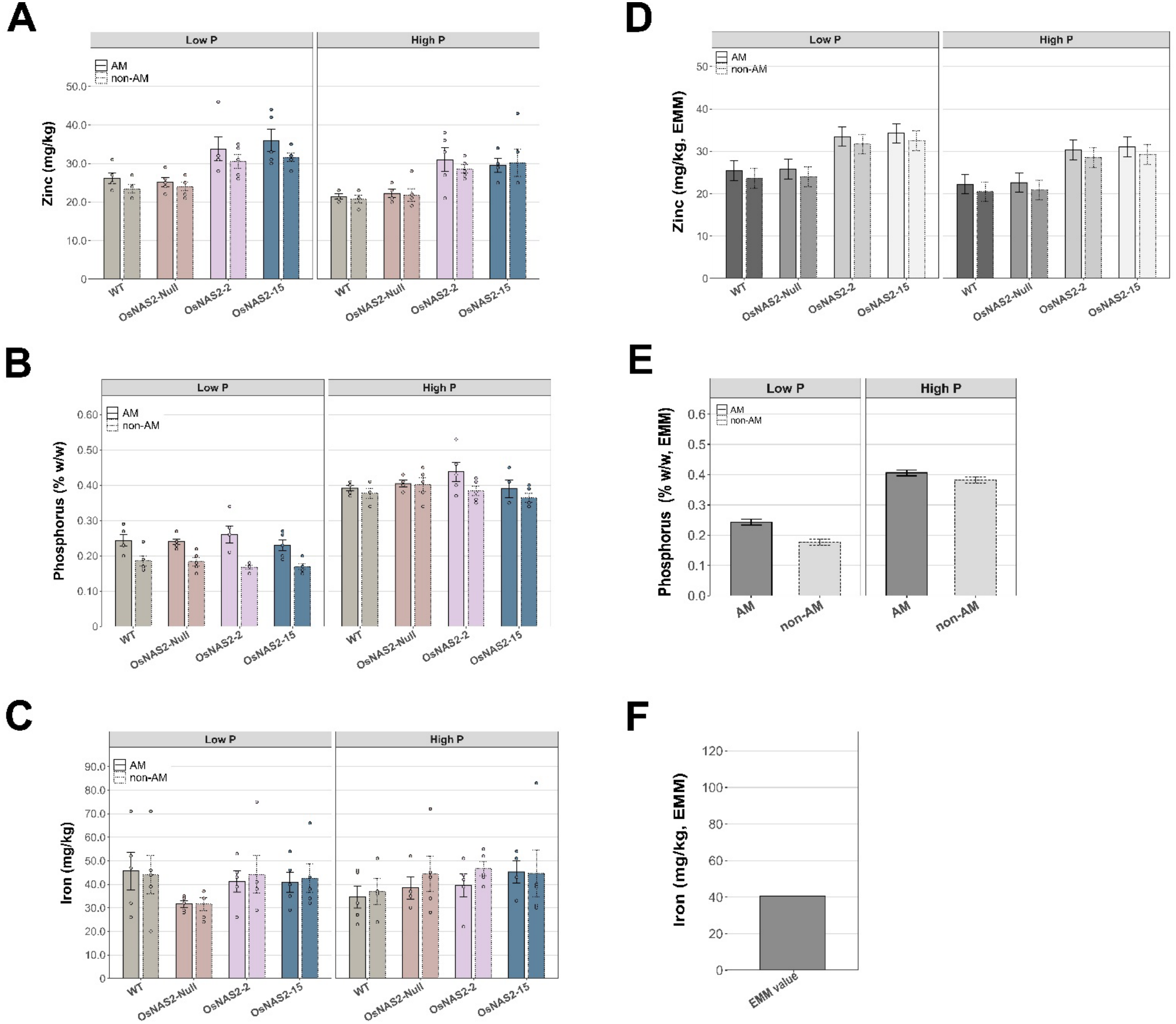
Wholegrain nutritional composition of wheat lines constitutively expressing the rice nicotianamine synthase 2 (*OsNAS2*) gene (*CE-OsNAS2-2* and *CE-OsNAS2-15* ), alongside the wild type (WT) and *CE-OsNAS2-Null* (*OsNAS2-Null*) controls, inoculated with the AM fungus *Rhizophagus irregularis* (AM, represented by solid line) or uninoculated (non-AM, represented by dotted lines), and grown under low or high soil P availability (5.5 or 35 mg kg⁻¹ Colwell-extractable P). (**A**) Grain zinc concentration (mg kg⁻¹). (**B**) Grain phosphorus concentration (% w/w). (**C**) Grain iron concentration (mg kg ¹). (**D–F**) Estimated marginal means (EMMs) of zinc, phosphorus, and iron concentrations, respectively, across AM and non-AM treatments at both P levels. In (D–F), error bars represent EMM ± half least significant difference (LSD) at 5%; non-overlapping error bars indicate significant differences. Insignificant effects, such as genotype, as determined by the linear model, are pooled and presented as a bar graph in (**E**) and (**F**).

**Figure 5:**
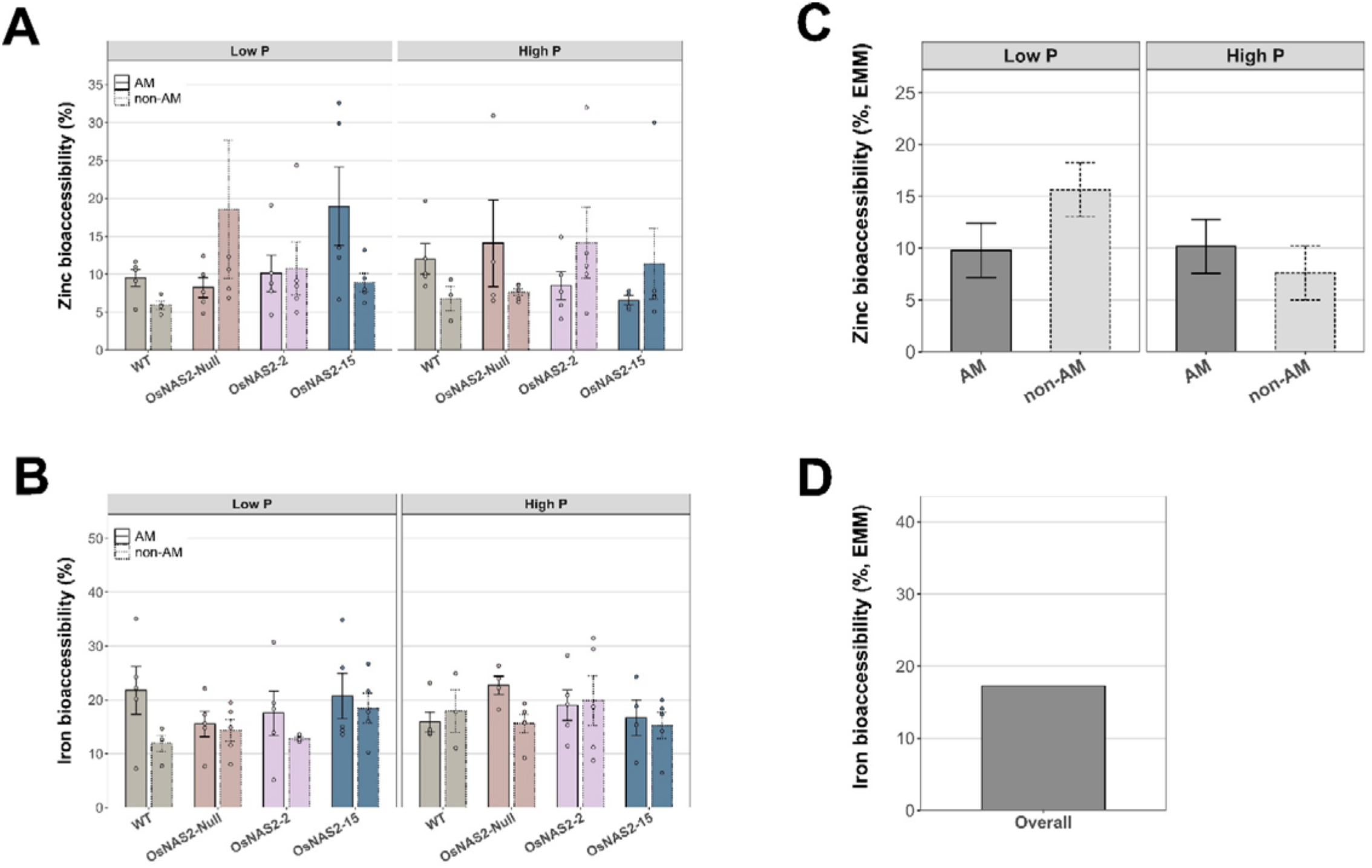
Micronutrient bioaccessibility of wheat lines constitutively expressing the rice nicotianamine synthase 2 (*OsNAS2*) gene (*CE-OsNAS2-2* and *CE-OsNAS2-15* ), alongside the wild type (WT) and *CE-OsNAS2-Null* (*OsNAS2-Null*) controls, inoculated with the AM fungus *Rhizophagus irregularis* (AM, represented by solid line) or uninoculated (non-AM, represented by dotted lines), and grown under low or high soil P availability (5.5 or 35 mg kg⁻¹ Colwell-extractable P). (**A**) Zinc bioaccessibility (%). (**B**) Iron bioaccessibility (%). In (**D–F**), error bars represent EMM ± half least significant difference (LSD) at 5%; non-overlapping error bars indicate significant differences. (**D–F**) Estimated marginal means (EMMs) of zinc, phosphorus, and iron bioaccessibility, respectively, across AM and non-AM treatments at both P levels. Insignificant effects such as genotype, as determined by the linear model, are pooled and presented as bar graphs in (**D–F**).

## Results

### 3.1 AM fungal colonisation

Arbuscular mycorrhizal (AM) fungal colonisation of plant roots varied significantly among the wheat genotypes in response to soil P availability, with colonisation increasing under low P (**Figure 1B-D**). Under low P, AM colonisation, measured using the gridline method, was 64% greater in CE-OsNAS2-15 roots and 72% greater in CE-OsNAS2-2 roots, compared to the CE-OsNAS2-Null. Similarly, AM colonisation was 29% greater in CE-OsNAS2-15 roots and 35% greater in CE-OsNAS2-2 roots, compared to the WT. In contrast, under high P, AM colonisation did not differ across the genotypes (**Figure 1**). The significant colonisation results were replicated in a second experiment using the same treatments and genotypes, conducted in the same greenhouse (**SF1**). The replicated results corroborated with the primary experiment, under low P, AM colonisation was enhanced by 55% and 52% in CE-OsNAS2-2 roots and 51% and 43% in CE-OsNAS2-15 roots, compared to the null and wild type, respectively (**SF1**).

### 3.2 Aboveground biomass

Wheat plants growing in the low P soil treatment accumulated less above ground biomass compared to those growing in the high P (**Figure 2B-E** and **Figure 3**). Under both soil P treatments, there were no significant genotype differences observed, while AM inoculation had a small effect on biomass. All AM plants had 2% decreased shoot dry weight (g) and 6% decreased grain weight (g), compared to the non-AM plants under both soil P conditions (**Figure 2D and 2E**). High-throughput phenotyping revealed that projected shoot area (PSA) increased rapidly across all treatments from 14 to 44 days after planting (DAP) (**Figure 3**). Throughout the plant life cycle no PSA interaction between AM fungi inoculation and the genotypes was observed. In the early stages of plant life, from 14 to 38 DAP, plants in high P conditions consistently exhibited increased PSA, with no differences between AM fungi inoculated and non-inoculated groups. However, by 44 DAP, significant variations emerged due to AM fungal inoculation treatment whereby the non-inoculated plants in high P conditions showed the greatest PSA and inoculated plants in low P exhibited significantly lower PSA.

### 3.3 Grain nutrition

Genotypic differences in grain Zn concentrations, measured using ICP-OES, of AM plants were detected under both soil P treatments (**Figure 4A and 4D**). Under both soil low and high soil P, grain Zn concentration was up to 37% higher in the *CE-OsNAS2* plants and 36% higher in *CE-OsNAS2-2* plants, compared to the WT and null controls (**Figure 4A and 4D**). All AM plants had 37% and 12% greater grain P concentrations in low P and high P, compared to the non-AM plants, respectively (**Figure 4B and 4E**).

### 3.4 Micronutrient bioaccessibility

Micronutrient bioaccessibility in the wholegrain, measured using INFOGEST *in vitro* digestion, varied with AM fungal inoculation and soil P availability. Under low soil P, all non-AM plants had 38% higher grain Zn bioaccessibility, compared to all AM plants, however, no effect was observed under high P (**Figure 5C and 5D**).

## Discussion

Our finding of enhanced AM fungal colonisation in wheat plants constitutively expressing the rice *OsNAS2* gene may be due to several factors. Firstly, the over-expression of *OsNAS2* may have stimulated altered root exudation patterns of phytosiderophores and enhanced activation of the common symbiosis signaling (SYM) pathways that improve fungal recognition and colonisation. The release of rhizosphere-active compounds plays a critical role in shaping the rhizosphere environment, thereby influencing AM fungal development and root colonisation efficiency (Gutjahr & Paszkowski, 2013; Nozoye et al., 2013; Smith & Smith, 2011). Because NA, synthesized by the NAS enzyme, serves as the precursor to the DMA, elevated *OsNAS2* overexpression could increase DMA production and thereby modify rhizosphere metal dynamics in ways that support fungal symbiosis.

In wheat, AM colonisation induces the expression of several nutrient transporter classes, including phosphate (Pi) transporters of the PHT1 family (e.g., TaPT11/TaPT10). Increased NA levels in *OsNAS2* overexpressing plants may accelerate colonisation by simultaneously (i) strengthening root-to-fungus signalling through enhanced phytosiderophore secretion and (ii) improving the mobilization and uptake of Zn and Fe, both of which are essential cofactors for AM fungal metabolism. These micronutrients are indispensable for fungal metabolism, and improved chelation and mobilization of Fe and Zn in the rhizosphere may significantly contribute to AM fungal establishment (Prity et al., 2020; Rajapitamahuni et al., 2023; Tian et al., 2019; Vert et al., 2002; Watts-Williams, Cavagnaro, et al., 2019). Although NAS overexpression in roots has not been linked to root architectural modifications, micronutrient homeostasis strongly influences root system development. In both *Arabidopsis thaliana* and rice (*Oryza sativa*), changes in Zn and Fe transporters (such as MTP1, ZIP12, HMA2/HMA4, IRT1, and YSL15) affect meristem activity, lateral root growth, and epidermal differentiation (Hussain et al., 2004; Lee et al., 2009; Milner et al., 2013; Thiébaut & Hanikenne, 2022). Such changes increase root surface complexity and cortical entry points, traits commonly associated with greater mycorrhizal colonisation potential (Gutjahr & Paszkowski, 2013; Smith & Smith, 2011). Whether similar architectural changes occur in *OsNAS2* wheat causing changes in the AM fungi colonisation response needs further investigation.

Arbuscular mycorrhizal fungi symbiosis is tightly regulated by soil P status, with high P typically limiting colonisation (Balzergue et al., 2013; Volpe et al., 2016; Wang et al., 2021). In our study, *OsNAS2* plants consistently exhibited greater AM colonisation than both *CE-OsNAS2-Null* and WT controls across P conditions. However, this increased colonisation did not consistently translate into aboveground growth gains. AM fungi are well-established C sinks in cereals, and colonized wheat plants typically provide significant C to their fungal partners in exchange for nutrients (Konvalinková et al., 2017; Sugiura et al., 2020; Thirkell et al., 2020). In the case of *OsNAS2* wheat, the increased colonisation may have amplified the C cost of symbiosis without delivering proportional growth benefits. In our study, patterns of projected shoot area (sPSA) and absolute growth rate (AGR) suggested that AM colonisation imposed measurable C costs. Across treatments, plants displayed rapid canopy expansion until DAP 38, followed by a plateau and eventual decline around DAP 44. Wheat grown under high P but without fungal inoculation achieved the largest sPSA, whereas plants under low P with AM inoculation had the lowest sPSA values, highlighting the dual stress of nutrient limitation and fungal C demand (Watts-Williams, Jewell, et al., 2019).

*OsNAS2* wheat plants colonized by AM fungi exhibited increased grain Zn and P concentrations compared with both *CE-OsNAS2-Null* and WT controls, however, these gains were offset by a reduction in Zn bioaccessibility. Higher grain Zn concentrations are frequently interpreted as indicators of nutritional improvement, but the extent to which Zn contributes to human health depends heavily on its chemical form and interactions with other compounds (Cakmak, 2007). In cereals, the strongest inhibitor of Zn bioavailability is phytic acid (phytate), which accounts for 65–85% of total grain P (Egli et al., 2004; Gibson, 2007; Hotz & Gibson, 2007). Because phytate strongly binds divalent metals such as Zn, the resulting complexes are insoluble and poorly absorbed in the human gut. To estimate Zn bioavailability, the phytate:Zn molar ratio has long been used as a proxy, with values above 15–20 linked to impaired absorption (Alvarez-Bustamante & Muñoz, 2024; Nguyen et al., 2025, 2026; Nsabimana et al., 2024). However, this metric provides only an indirect measure, failing to account for the biochemical complexity of human digestion. To address this limitation, our study employed the standardized INFOGEST *in vitro* digestion model, which replicates gastrointestinal conditions including pH changes and enzymatic activity (Brodkorb et al., 2019). The observed reduction in Zn bioaccessibility in AM-colonized *OsNAS2* plants likely results from the combined effects of elevated P uptake and subsequent phytate accumulation. Interestingly, under high P conditions, total grain Zn concentrations decreased, suggesting that excessive P may alter Zn uptake dynamics by driving phytate synthesis and changing Zn partitioning pathways. This observation is consistent with evidence across cereals that Zn loading under AM colonisation is often accompanied by increased phytate levels, resulting in reduced bioavailability (Qi et al., 2022). Our digestion assays confirm this by demonstrating that most of the additional Zn in *OsNAS2*-AM wheat occurred in a non-soluble fraction. In contrast to Zn, grain Fe concentrations were unaffected by AM colonisation under either soil P condition. The interaction between wheat, AM fungi, and Fe uptake remains poorly resolved, although NAS overexpression has been shown to enhance grain Fe loading and bioavailability via NA- and DMA-mediated chelation (Curie et al., 2009). The lack of detectable AM effects on grain Fe in our study may reflect the limited Fe availability in the experimental soil, which could have constrained the potential contribution of fungal pathways to Fe acquisition. Although our study revealed complex trade-offs between Zn accumulation and bioaccessibility, it provides the first integrated evidence that AM fungi can interact with transgenic wheat to influence micronutrient delivery from root colonisation through to the human digestion stage. By demonstrating that NAS-driven processes and AM fungi symbiosis converge in shaping grain mineral composition, this work establishes a foundation for future strategies to harness both genetic and microbial interventions to enhance the nutritional value of staple crops.

## Supporting information

All Supplementary material

## Author Contributions

RP, SJWW, ATJ, JTB, CB, NJ and BB conceptualized the project. RP, SJWW and AATJ sourced project funding and provided resources for the project. RP and JTB set up the Smarthouse trial and RP conducted all colonisation and *in vitro* digestions. BB supervised the and managed the Smarthouse trial. CB, NJ and RP analysed the data. RP curated all data and prepared figures. RP prepared the original draft and incorporated revisions. SJWW, AATJ, CB and BB provided revisions. All authors have read and approved the submitted manuscript.

## Acknowledgments

This work was supported by a postgraduate award from the University of Adelaide’s Australian Plant Phenomics Network (APPN) and the Caroline Kay Scholarship from the University of Melbourne’s School of BioSciences awarded to RP. SJWW was supported by an Australian Research Council DECRA (DE210100908). We thank Lidia Mischis, Nicole Bond, Fiona Norrish, and Pooja Vashisht for technical assistance, and George Sainsbury and Haoyu Lou for computational support. We are grateful to Thi Diem Nguyen (University of Adelaide) for providing training and assistance to RP with colonisation work, and to Alex Duan and Yukie O’Bryan (University of Melbourne, TrACEES platform) for training and support with ICP-OES analyses.

## Data availability

The data that support the findings of this study are available from the corresponding author upon request.

## AI generative statement

The manuscript content and the figures were designed without the use of any generative AI.

## References

Abu-Elsaoud, A. M., Nafady, N. A., & Abdel-Azeem, A. M. (2017). Arbuscular mycorrhizal strategy for zinc mycoremediation and diminished translocation to shoots and grains in wheat. PLoS ONE, 12(11). 10.1371/journal.pone.0188220

Agnolucci, M., Avio, L., Pepe, A., Turrini, A., Cristani, C., Bonini, P., Cirino, V., Colosimo, F., Ruzzi, M., & Giovannetti, M. (2019). Bacteria associated with a commercial mycorrhizal inoculum: Community composition and multifunctional activity as assessed by illumina sequencing and culture-dependent tools. Frontiers in Plant Science, 9. 10.3389/fpls.2018.01956

Alvarez-Bustamante, J. A., & Muñoz, A. M. (2024). Modeling Zinc Absorption in the Adult Population of Colombia: Insights for Nutritional Evaluation and Intervention Strategies. Biological Trace Element Research, 203(1), 105. 10.1007/S12011-024-04180-X

Balzergue, C., Chabaud, M., Barker, D. G., Bécard, G., & Rochange, S. F. (2013). High phosphate reduces host ability to develop arbuscular mycorrhizal symbiosis without affecting root calcium spiking responses to the fungus. Frontiers in Plant Science, 4(OCT). 10.3389/fpls.2013.00426

Beasley, J. T., Bonneau, J. P., Sánchez-Palacios, J. T., Moreno-Moyano, L. T., Callahan, D. L., Tako, E., Glahn, R. P., Lombi, E., & Johnson, A. A. T. (2019). Metabolic engineering of bread wheat improves grain iron concentration and bioavailability. Plant Biotechnology Journal, 17(8), 1514–1526. 10.1111/pbi.13074

Beasley, J. T., Hart, J. J., Tako, E., Glahn, R. P., & Johnson, A. A. T. (2019). Investigation of Nicotianamine and 2? Deoxymugineic Acid as Enhancers of Iron Bioavailability in Caco-2 Cells. Nutrients, 11.

Beasley, J. T., Johnson, A. A. T., Kolba, N., Bonneau, J. P., Glahn, R. P., Ozeri, L., Koren, O., & Tako, E. (2020). Nicotianamine-chelated iron positively affects iron status, intestinal morphology and microbial populations in vivo (Gallus gallus). Scientific Reports, 10(1), 1–14. 10.1038/s41598-020-57598-3

Borrill, P., Connorton, J. M., Balk, J., Miller, A. J., Sanders, D., & Uauy, C. (2014). Biofortification of wheat grain with iron and zinc: Integrating novel genomic resources and knowledge from model crops. In Frontiers in Plant Science (Vol. 5, Number FEB). 10.3389/fpls.2014.00053

Brodkorb, A., Egger, L., Alminger, M., Alvito, P., Assunção, R., Ballance, S., Bohn, T., Bourlieu-Lacanal, C., Boutrou, R., Carrière, F., Clemente, A., Corredig, M., Dupont, D., Dufour, C., Edwards, C., Golding, M., Karakaya, S., Kirkhus, B., Le Feunteun, S., … Recio, I. (2019). INFOGEST static in vitro simulation of gastrointestinal food digestion. Nature Protocols, 14(4), 991–1014. 10.1038/s41596-018-0119-1

Cakmak, I., & Kutman, U. B. (2018). Agronomic biofortification of cereals with zinc: a review. European Journal of Soil Science, 69(1), 172–180. 10.1111/ejss.12437

Chu, Q., Zhang, L., Zhou, J., Yuan, L., Chen, F., Zhang, F., Feng, G., & Rengel, Z. (2020). Soil plant-available phosphorus levels and maize genotypes determine the phosphorus acquisition efficiency and contribution of mycorrhizal pathway. Plant and Soil, 449(1–2), 357–371. 10.1007/s11104-020-04494-4

Coccina, A., Cavagnaro, T. R., Pellegrino, E., Ercoli, L., McLaughlin, M. J., & Watts-Williams, S. J. (2019). The mycorrhizal pathway of zinc uptake contributes to zinc accumulation in barley and wheat grain. BMC Plant Biology, 19(1). 10.1186/s12870-019-1741-y

Eagling, T., Wawer, A. A., Shewry, P. R., Zhao, F. J., & Fairweather-Tait, S. J. (2014). Iron bioavailability in two commercial cultivars of wheat: Comparison between wholegrain and white flour and the effects of nicotianamine and 2′-deoxymugineic acid on iron uptake into Caco-2 cells. Journal of Agricultural and Food Chemistry, 62(42), 10320–10325. 10.1021/jf5026295

El Mazlouzi, M., Morel, C., Chesseron, C., Robert, T., & Mollier, A. (2020). Contribution of External and Internal Phosphorus Sources to Grain P Loading in Durum Wheat (Triticum durum L.) Grown Under Contrasting P Levels. Frontiers in Plant Science, 11. 10.3389/fpls.2020.00870

El Mazlouzi, M., Morel, C., Robert, T., Chesseron, C., Salon, C., Cornu, J. Y., & Mollier, A. (2022). The Dynamics of Phosphorus Uptake and Remobilization during the Grain Development Period in Durum Wheat Plants. Plants, 11(8). 10.3390/plants11081006

Gupta, O. P., Singh, A., Pandey, V., Sendhil, R., Khan, M. K., Pandey, A., Kumar, S., Hamurcu, M., Ram, S., & Singh, G. (2023). Critical assessment of wheat biofortification for iron and zinc: a comprehensive review of conceptualization, trends, approaches, bioavailability, health impact, and policy framework. In Frontiers in Nutrition (Vol. 10). Frontiers Media SA. 10.3389/fnut.2023.1310020

Gutjahr, C., & Paszkowski, U. (2013). Multiple control levels of root system remodeling in arbuscular mycorrhizal symbiosis. In Frontiers in Plant Science (Vol. 4, Number JUN). Frontiers Research Foundation. 10.3389/fpls.2013.00204

Hussain, D., Haydon, M. J., Wang, Y., Wong, E., Sherson, S. M., Young, J., Camakaris, J., Harper, J. F., & Cobbett, C. S. (2004). P-type ATPase heavy metal transporters with roles in essential zinc homeostasis in arabidopsis. Plant Cell, 16(5), 1327–1339. 10.1105/tpc.020487

Ivanov, S., Austin, J., Berg, R. H., & Harrison, M. J. (2019). Extensive membrane systems at the host–arbuscular mycorrhizal fungus interface. Nature Plants, 5(2), 194–203. 10.1038/s41477-019-0364-5

Konvalinková, T., Püschel, D., Řezáčová, V., Gryndlerová, H., & Jansa, J. (2017). Carbon flow from plant to arbuscular mycorrhizal fungi is reduced under phosphorus fertilization. Plant and Soil, 419(1–2), 319–333. 10.1007/s11104-017-3350-6

Lee, S., Chiecko, J. C., Kim, S. A., Walker, E. L., Lee, Y., Guerinot, M. Lou, & An, G. (2009). Disruption of OsYSL15 leads to iron inefficiency in rice plants 1[C][W][OA]. Plant Physiology, 150(2), 786–800. 10.1104/pp.109.135418

Lee, S., Kim, Y. S., Jeon, U. S., Kim, Y. K., Schjoerring, J. K., & An, G. (2012). Activation of rice nicotianamine synthase 2 (OsNAS2) enhances iron availability for biofortification. Molecules and Cells, 33(3), 269–275. 10.1007/s10059-012-2231-3

Lehmann, A., & Rillig, M. C. (2015). Arbuscular mycorrhizal contribution to copper, manganese and iron nutrient concentrations in crops - A meta-analysis. Soil Biology and Biochemistry, 81, 147–158. 10.1016/j.soilbio.2014.11.013

Liu, Y., Xiong, Z., Wu, W., Ling, H. Q., & Kong, D. (2023). Iron in the Symbiosis of Plants and Microorganisms. In Plants (Vol. 12, Number 10). MDPI. 10.3390/plants12101958

Luginbuehl, L. H., & Oldroyd, G. E. D. (2017). Understanding the Arbuscule at the Heart of Endomycorrhizal Symbioses in Plants. In Current Biology (Vol. 27, Number 17, pp. R952–R963). Cell Press. 10.1016/j.cub.2017.06.042

Milner, M. J., Seamon, J., Craft, E., & Kochian, L. V. (2013). Transport properties of members of the ZIP family in plants and their role in Zn and Mn homeostasis. Journal of Experimental Botany, 64(1), 369–381. 10.1093/jxb/ers315

Mishra, V., Gupta, A., Kaur, P., Singh, S., Singh, N., Gehlot, P., & Singh, J. (2016). Synergistic effects of Arbuscular mycorrhizal fungi and plant growth promoting rhizobacteria in bioremediation of iron contaminated soils. International Journal of Phytoremediation, 18(7), 697–703. 10.1080/15226514.2015.1131231

Nguyen, T. D., Johnson, A. A. T., Lombi, E., Doolette, C. L., Smith, E., & Watts-Williams, S. J. (2026). Arbuscular mycorrhizal fungal inoculation increases the bioavailability of zinc and iron in wheat grain. Plants People Planet, 8(3), 924–936. 10.1002/ppp3.70051

Nguyen, T. D., Sai, N., Johnson, A. A. T., Lombi, E., Smith, E., Doolette, C. L., Cavagnaro, T. R., & Watts-Williams, S. J. (2025). Arbuscular mycorrhizal fungi increase aleurone layer zinc concentration but reduce overall zinc bioavailability in rice grain. Plants People Planet. 10.1002/ppp3.10633

Nozoye, T., Nakanishi, H., & Nishizawa, N. K. (2013). Characterizing the Crucial Components of Iron Homeostasis in the Maize Mutants ys1 and ys3. PLoS ONE, 8(5). 10.1371/journal.pone.0062567

Nsabimana, S., Ismail, T., & Lazarte, C. E. (2024). Enhancing iron and zinc bioavailability in maize (Zea mays) through phytate reduction: the impact of fermentation alone and in combination with soaking and germination. Frontiers in Nutrition, 11, 1478155. 10.3389/FNUT.2024.1478155

Pellegrino, E., Öpik, M., Bonari, E., & Ercoli, L. (2015). Responses of wheat to arbuscular mycorrhizal fungi: A meta-analysis of field studies from 1975 to 2013. Soil Biology and Biochemistry, 84, 210–217. 10.1016/j.soilbio.2015.02.020

Prity, S. A., Sajib, S. A., Das, U., Rahman, M. M., Haider, S. A., & Kabir, A. H. (2020). Arbuscular mycorrhizal fungi mitigate Fe deficiency symptoms in sorghum through phytosiderophore-mediated Fe mobilization and restoration of redox status. Protoplasma, 257(5), 1373–1385. 10.1007/s00709-020-01517-w

Rajapitamahuni, S., Kang, B. R., & Lee, T. K. (2023). Exploring the Roles of Arbuscular Mycorrhizal Fungi in Plant–Iron Homeostasis. In Agriculture (Switzerland) (Vol. 13, Number 10). Multidisciplinary Digital Publishing Institute (MDPI). 10.3390/agriculture13101918

Rashid, M. I., Mujawar, L. H., Shahzad, T., Almeelbi, T., Ismail, I. M. I., & Oves, M. (2016). Bacteria and fungi can contribute to nutrients bioavailability and aggregate formation in degraded soils. In Microbiological Research (Vol. 183, pp. 26–41). Elsevier GmbH. 10.1016/j.micres.2015.11.007

Singh, S. P., Keller, B., Gruissem, W., & Bhullar, N. K. (2017). Rice NICOTIANAMINE SYNTHASE 2 expression improves dietary iron and zinc levels in wheat. Theoretical and Applied Genetics, 130(2), 283–292. 10.1007/s00122-016-2808-x

Smith, S. E., & Smith, F. A. (2011). Roles of arbuscular mycorrhizas in plant nutrition and growth: New paradigms from cellular to ecosystem scales. Annual Review of Plant Biology, 62, 227–250. 10.1146/annurev-arplant-042110-103846

Sugiura, Y., Akiyama, R., Tanaka, S., Yano, K., & Kameoka, H. (2020). Myristate can be used as a carbon and energy source for the asymbiotic growth of arbuscular mycorrhizal fungi. PNAS, 117(41), 25779–25788. 10.1073/pnas.2006948117/-/DCSupplemental

Tamayo, E., Knight, S. A. B., Valderas, A., Dancis, A., & Ferrol, N. (2018). The arbuscular mycorrhizal fungus Rhizophagus irregularis uses a reductive iron assimilation pathway for high-affinity iron uptake. Environmental Microbiology, 20(5), 1857–1872. 10.1111/1462-2920.14121

Thiébaut, N., & Hanikenne, M. (2022). Zinc deficiency responses: Bridging the gap between Arabidopsis and dicotyledonous crops. In Journal of Experimental Botany (Vol. 73, Number 6, pp. 1699–1716). Oxford University Press. 10.1093/jxb/erab491

Thirkell, T. J., Pastok, D., & Field, K. J. (2020). Carbon for nutrient exchange between arbuscular mycorrhizal fungi and wheat varies according to cultivar and changes in atmospheric carbon dioxide concentration. Global Change Biology, 26(3), 1725–1738. 10.1111/gcb.14851

Tian, H., Wang, R., Li, M., Dang, H., & Solaiman, Z. M. (2019). Molecular signal communication during arbuscular mycorrhizal formation induces significant transcriptional reprogramming of wheat (Triticum aestivum) roots. Annals of Botany, 124(6), 1109–1119. 10.1093/aob/mcz119

Tran, B. T. T., Cavagnaro, T. R., Able, J. A., & Watts-Williams, S. J. (2021). Bioavailability of zinc and iron in durum wheat: A trade-off between grain weight and nutrition? Plants People Planet, 3(5), 627–639. 10.1002/ppp3.10151

Vert, G., Grotz, N., Dédaldéchamp, F., Gaymard, F., Guerinot, M. Lou, Briat, J.-F., & Curie, C. (2002). IRT1, and Arabidopsis Transporter Essential for Iron Uptake from the Soil and for Plant. In Source: The Plant Cell (Vol. 14, Number 6). http://www.jstor.orgURL:http://www.jstor.org/stable/3871600http://www.jstor.org/stable/3871600?seq=1&cid=pdf-reference#references_tab_contents

Volpe, V., Giovannetti, M., Sun, X. G., Fiorilli, V., & Bonfante, P. (2016). The phosphate transporters LjPT4 and MtPT4 mediate early root responses to phosphate status in non mycorrhizal roots. Plant Cell and Environment, 39(3), 660–671. 10.1111/pce.12659

Wang, Y., Duran, H. G. S., van Haarst, J. C., Schijlen, E. G. W. M., Ruyter-Spira, C., Medema, M. H., Dong, L., & Bouwmeester, H. J. (2021). The role of strigolactones in P deficiency induced transcriptional changes in tomato roots. BMC Plant Biology, 21(1). 10.1186/s12870-021-03124-0

Watts-Williams, S. J., Cavagnaro, T. R., & Tyerman, S. D. (2019). Variable effects of arbuscular mycorrhizal fungal inoculation on physiological and molecular measures of root and stomatal conductance of diverse Medicago truncatula accessions. Plant Cell and Environment, 42(1), 285–294. 10.1111/pce.13369

Watts-Williams, S. J., Jewell, N., Brien, C., Berger, B., Garnett, T., & Cavagnaro, T. R. (2019). Using high-throughput phenotyping to explore growth responses to mycorrhizal fungi and zinc in three plant species. Plant Phenomics, 2019. 10.34133/2019/5893953

Wipf, D., Krajinski, F., van Tuinen, D., Recorbet, G., & Courty, P. E. (2019). Trading on the arbuscular mycorrhiza market: from arbuscules to common mycorrhizal networks. In New Phytologist (Vol. 223, Number 3, pp. 1127–1142). Blackwell Publishing Ltd. 10.1111/nph.15775

Zheng, L., Cheng, Z., Ai, C., Jiang, X., Bei, X., Zheng, Y., Glahn, R. P., Welch, R. M., Miller, D. D., Lei, X. G., & Shou, H. (2010). Nicotianamine, a novel enhancer of rice iron bioavailability to humans. PLoS ONE, 5(4), 1–7. 10.1371/journal.pone.0010190

