## Supplementary material for "Constitutive expression of the *OsNAS2* gene in wheat enhances arbuscular mycorrhizal colonisation, with trade-offs in grain zinc bioaccessibility": All Supplementary material

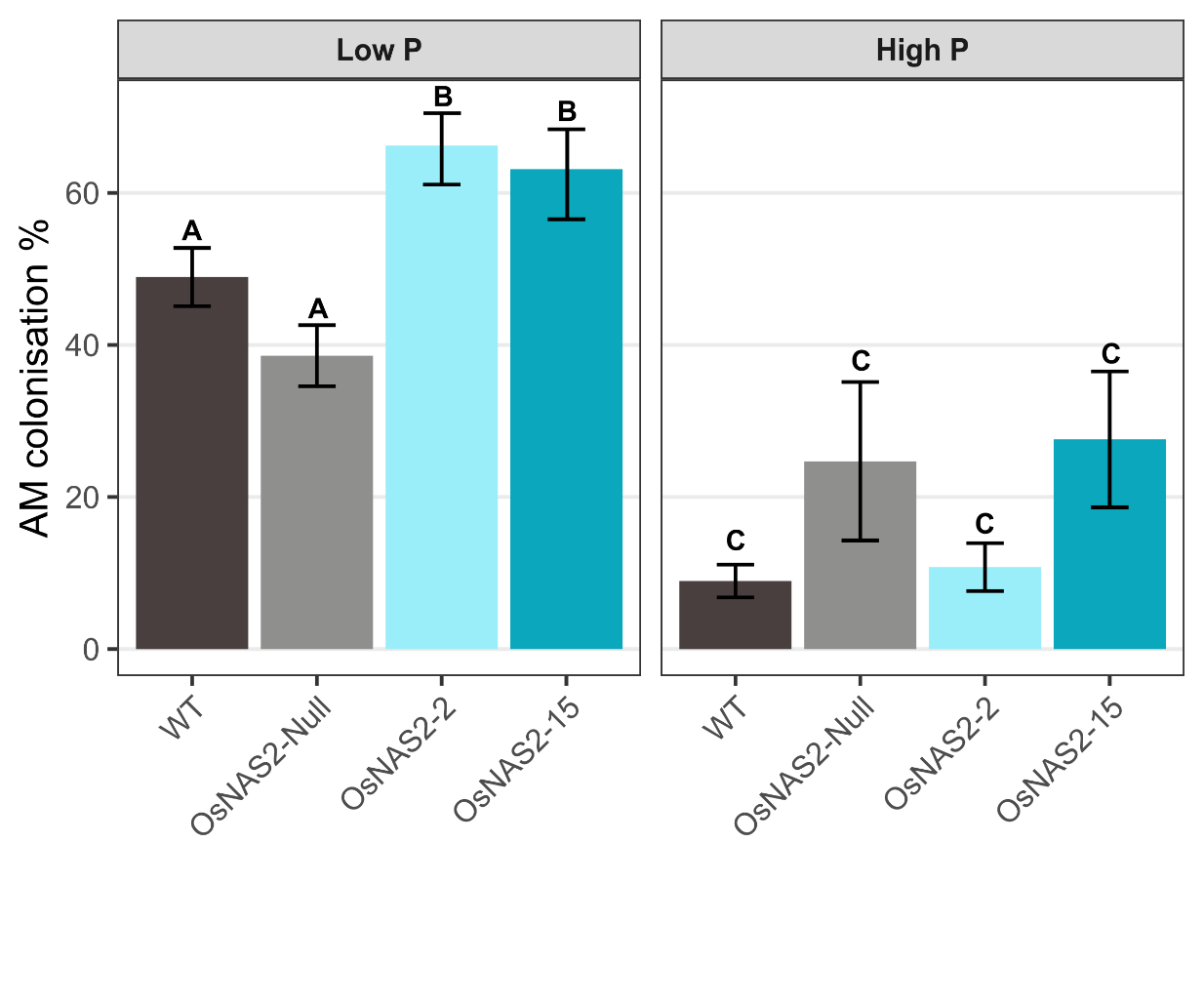

**Supplementary Figure SF1:** Repeat AM fungal colonisation of wheat lines constitutively expressing the rice nicotianamine synthase 2 (*OsNAS2*) gene (*CE-OsNAS2-2* and *CE-OsNAS2-15* ), alongside the wild type (WT) and *CE-OsNAS2-Null* (OsNAS2-Null) controls, inoculated with the AM fungus *Rhizophagus irregularis* and grown under low or high soil P availability (5.5 or 35 mg kg⁻¹ Colwell-extractable P). Error bars represent SEM of five biological replicates (n = 5). Different letters (A–C) indicate significant differences between means. Means followed by the same letter are not significant at the 5% significance level as determined by two-way ANOVA (Tukey’s HSD).

.

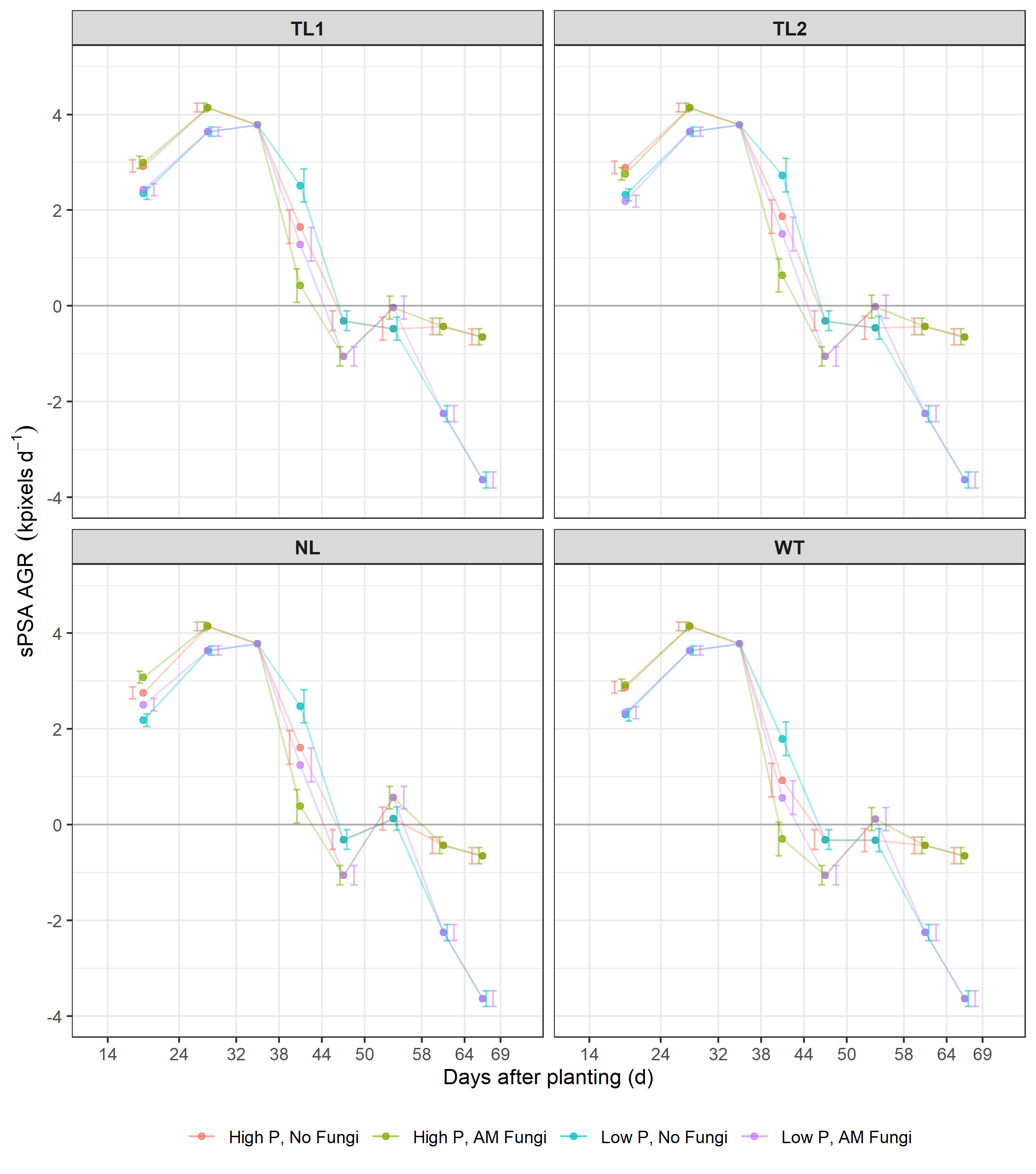

**Supplementary Figure SF2**: Estimated marginal means (EMMs) of the average Absolute Growth Rates of the smoothed Projected Shoot Area (sPSA AGR) for two Phosphorus (P) levels, two Fungi levels and four genotypes for Days after Planting (DAP) intervals 14-24, 24-32, 32-38, 38-44, 44-50, 50-58, 58-64, and 64-69. Error bars are an EMM $\pm$ half-LSD (5%). Two EMMs from the same DAP are significantly different if their error bars do not overlap.

**Supplementary Table ST1:** The p-values of the Wald $F$-statistics for the plant traits that test for the four interactions plus three main effects derived from the three treatment factors. Statistically significant terms ($p\leq0.05$) are flagged with an asterisk (*). For each trait, na indicates that the test for the term is not applicable because of a significant higher-order interaction term involving the factor(s) in the na term.

| Trait | L:P:F | L:P | L:F | P:F | L | P | F |
| --- | --- | --- | --- | --- | --- | --- | --- |
| sPSA 14 | 0.210 | 0.491 | 0.068 | 0.741 | 0.587 | * <0.001 | * 0.007 |
| sPSA 24 | 0.128 | 0.725 | * 0.043 | 0.623 | na | * <0.001 | na |
| sPSA 32 | 0.052 | 0.739 | 0.096 | 0.392 | 0.287 | * <0.001 | 0.167 |
| sPSA 38 | 0.080 | 0.988 | 0.110 | 0.983 | 0.301 | * <0.001 | 0.498 |
| sPSA 44 | 0.122 | 0.343 | 0.106 | 0.335 | 0.159 | * 0.014 | * 0.004 |
| sPSA 50 | 0.070 | 0.283 | 0.221 | 0.133 | 0.206 | * 0.043 | * <0.001 |
| sPSA 58 | 0.143 | 0.196 | 0.654 | 0.292 | 0.079 | * 0.035 | * 0.009 |
| sPSA 64 | 0.275 | 0.095 | 0.961 | 0.198 | 0.053 | * <0.001 | * 0.002 |
| sPSA 69 | 0.301 | 0.092 | 0.961 | 0.071 | 0.125 | * <0.001 | * 0.002 |
| sPSA AGR 14-24 | 0.115 | 0.897 | * 0.047 | 0.427 | na | * <0.001 | na |
| sPSA AGR 24-32 | 0.103 | 0.403 | 0.493 | 0.333 | 0.479 | * <0.001 | 0.776 |
| sPSA AGR 32-38 | 0.655 | 0.284 | 0.315 | 0.182 | 0.265 | 0.522 | 0.418 |
| sPSA AGR 38-44 | 0.529 | 0.073 | 0.626 | 0.123 | * 0.019 | * <0.001 | * <0.001 |
| sPSA AGR 44-50 | 0.210 | 0.636 | 0.058 | 0.184 | 0.243 | 0.801 | * <0.001 |
| sPSA AGR 50-58 | 0.800 | 0.425 | 0.250 | 0.439 | * 0.010 | 0.515 | * 0.002 |
| sPSA AGR 58-64 | 0.828 | 0.460 | 0.241 | 0.503 | 0.090 | * <0.001 | 0.140 |
| sPSA AGR 64-69 | 0.808 | 0.227 | 0.270 | 0.066 | 0.500 | * <0.001 | 0.927 |
| sPSA RGR 14-24 | 0.197 | 0.750 | 0.086 | 0.341 | 0.462 | * <0.001 | 0.130 |
| sPSA RGR 24-32 | 0.775 | 0.235 | 0.699 | 0.398 | 0.968 | * 0.027 | 0.107 |
| sPSA RGR 32-38 | 0.621 | 0.239 | 0.339 | 0.152 | 0.255 | * <0.001 | 0.214 |
| sPSA RGR 38-44 | 0.703 | 0.061 | 0.740 | 0.146 | * 0.020 | * <0.001 | * <0.001 |
| sPSA RGR 44-50 | 0.277 | 0.613 | * 0.048 | 0.128 | na | 0.925 | na |
| sPSA RGR 50-58 | 0.718 | 0.320 | 0.215 | 0.488 | * 0.013 | 0.586 | * 0.002 |
| sPSA RGR 58-64 | 0.959 | 0.389 | 0.477 | 0.636 | 0.097 | * <0.001 | 0.083 |
| sPSA RGR 64-69 | 0.512 | 0.643 | 0.301 | 0.197 | 0.691 | * <0.001 | 0.686 |
| sWUR 24-32 | 0.722 | 0.934 | 0.392 | 0.579 | 0.878 | * 0.009 | 0.516 |
| sWUR 32-38 | 0.259 | 0.252 | 0.614 | 0.326 | 0.741 | 0.585 | * 0.017 |
| sWUR 38-44 | 0.271 | * 0.044 | 0.246 | 0.453 | na | na | * <0.001 |
| sWUR 44-50 | 0.100 | 0.072 | 0.397 | 0.395 | 0.399 | * <0.001 | * <0.001 |
| sWUR 50-58 | 0.245 | 0.091 | 0.850 | 0.213 | 0.817 | * <0.001 | * 0.010 |
| sWUR 58-64 | 0.243 | 0.066 | 0.787 | 0.301 | 0.537 | * <0.001 | * 0.002 |
| sWUR 64-69 | 0.188 | 0.405 | 0.578 | 0.185 | 0.420 | * <0.001 | * 0.011 |
| sWUI 24-32 | 0.258 | 0.412 | 0.739 | 0.303 | 0.593 | * <0.001 | 0.778 |
| sWUI 32-38 | 0.718 | 0.689 | 0.318 | 0.438 | 0.134 | 0.621 | 0.721 |
| sWUI 38-44 | 0.585 | 0.082 | 0.553 | 0.103 | * 0.016 | * <0.001 | * <0.001 |
| sWUI 44-50 | 0.335 | 0.639 | * 0.033 | 0.138 | na | 0.658 | na |
| sWUI 50-58 | 0.810 | 0.488 | 0.275 | 0.571 | * 0.010 | 0.618 | * 0.002 |
| sWUI 58-64 | 0.742 | 0.185 | 0.089 | 0.927 | 0.132 | * <0.001 | * 0.044 |
| sWUI 64-69 | 0.305 | 0.127 | 0.092 | 0.186 | 0.407 | * <0.001 | 0.430 |
| Shoot DW | 0.175 | 0.624 | 0.496 | 0.903 | 0.101 | * <0.001 | * <0.001 |
| Estimated Grain Weight | 0.052 | 0.710 | 0.544 | 0.055 | 0.830 | * <0.001 | * 0.004 |
| Measured Grain Weight | 0.056 | 0.729 | 0.136 | 0.128 | 0.667 | * <0.001 | * 0.003 |
| Seed Count | 0.145 | 0.481 | 0.191 | 0.337 | 0.490 | 0.134 | * 0.033 |
| Zn Concentration | 0.693 | 0.862 | 0.863 | 0.167 | * <0.001 | * <0.001 | * 0.044 |
| P Concentration | 0.947 | 0.549 | 0.125 | * 0.003 | 0.352 | na | na |
| Fe Concentration | 0.977 | 0.107 | 0.925 | 0.605 | 0.647 | 0.735 | 0.425 |
| Zn Bioaccessibility | 0.906 | 0.916 | 0.829 | * 0.049 | 0.311 | na | na |
| P Bioaccessibility | 0.565 | 0.442 | 0.391 | 0.177 | 0.661 | * <0.001 | * 0.002 |
| Fe Bioaccessibility | 0.374 | 0.666 | 0.948 | 0.590 | 0.704 | 0.348 | 0.978 |

**Supplementary Table ST2.** Baseline soil phosphorus (P) and DTPA-extractable micronutrient (Fe, Mn, Cu, Zn) concentrations of the high P and low P soil treatments used during the experiment. Plant-available P was extracted using the Colwell method (0.5 M NaHCO₃). All values are expressed as mg kg⁻¹ soil.

| **Parameter** | **Unit** | **High P** | **Low P** |
| --- | --- | --- | --- |
| Colwell P | mg/kg | 35 | 5.5 |
| Iron (Fe) | mg/kg | 5.1 | 4.6 |
| Manganese (Mn) | mg/kg | 3.3 | 3.1 |
| Copper (Cu) | mg/kg | 0.92 | 0.85 |
| Zinc (Zn) | mg/kg | 0.21 | 0.19 |

**Supplementary Table ST3.** Macronutrient and Fe composition of the modified Long Ashton nutrient solution (Hewitt, 1952). Individual stocks were prepared and combined to produce a 10x concentrate; the working 1x solution was prepared by 1:9 dilution with reverse osmosis (RO) water. pH adjusted to 5.8. All micronutrients were combined into a single 1 L cocktail stock; 10 mL of this cocktail was added per litre of 10× solution prior to dilution. Final 1× concentrations are expressed in µM.

|  | **Compound** | | **Mol. weight (g/mol)** | | **g/L (stock)** | **g/500 mL (stock)** | | **Stock conc. (mM)** | | **mL/L for 10X** | | **Conc. in 10X (mM)** | **Final conc. in 1X (mM)** |
| --- | --- | --- | --- | --- | --- | --- | --- | --- | --- | --- | --- | --- | --- |
| Macronutrients | Potassium sulphate (K₂SO₄) | | 174.25 | | 43.56 | 21.78 | | 250 | | 80 | | 20 | 2.0 |
|  | Magnesium sulphate heptahydrate (MgSO₄·7H₂O) | | 246.48 | | 92.43 | 46.22 | | 375 | | 40 | | 15 | 1.5 |
|  | Calcium chloride dihydrate (CaCl₂·2H₂O) | | 147.02 | | 147.02 | 73.51 | | 1000 | | 30 | | 30 | 3.0 |
|  | Ammonium sulphate [(NH₄)₂SO₄] | | 132.14 | | 264.28 | 132.14 | | 2000 | | 20 | | 40 | 4.0 |
|  | Sodium nitrate (NaNO₃) | | 84.99 | | 169.98 | 84.99 | | 2000 | | 40 | | 80 | 8.0 |
| Iron | Ferric sodium EDTA [Fe(III)Na-EDTA] | | 367.04 | | 36.70 | 18.35 | | 100 | | 10 | | 1 | 0.1 |
| **Compound** | | **Mol. weight (g/mol)** | | **g/L (stock)** | | | **g/500 mL (stock)** | | **Stock conc. (mM)** | | **Final conc. in 1X (µM)** | | |
| Boric acid (H₃BO₃) | | 61.83 | | 2.860 | | | 1.430 | | 46.26 | | 46.26 | | |
| Manganese chloride tetrahydrate (MnCl₂·4H₂O) | | 197.90 | | 1.810 | | | 0.905 | | 9.15 | | 9.15 | | |
| Zinc sulphate (ZnSO₄) | | 161.47 | | 0.220 | | | 0.110 | | 1.36 | | 1.36 | | |
| Cupric sulphate pentahydrate (CuSO₄·5H₂O) | | 249.68 | | 0.080 | | | 0.040 | | 0.32 | | 0.32 | | |
| Sodium molybdate (Na₂MoO₄) | | 205.92 | | 0.025 | | | 0.013 | | 0.12 | | 0.12 | | |
